# Computational Design Limits of Autonomous Gradient-Seeking DNA Micro/Nanoswimmers Under Brownian and Vascular Constraints

**DOI:** 10.64898/2026.12.09.772653

**Authors:** Thomas J. Heiman

**Affiliations:** Davenport University

**Keywords:** DNA origami, microswimmers, chemotaxis, Brownian motion, rotational diffusion, vascular transport, run-and-tumble, molecular ratchets, computational design, negative results

## Abstract

Autonomous gradient-seeking DNA micro- and nanoswimmers offer a conceptual route toward programmable molecular transport, but their feasibility is constrained by rotational Brownian motion, sensing dynamics, propulsion, actuation and environmental interactions. We investigated these constraints using a staged computational design and falsification framework with progressively stronger physical assumptions, matched ablation controls and predefined qualification criteria. Historical screening results indicated that restoring the dimensions of an approximately 33 nm DNA-derived geometry eliminated previously promising navigation performance. Larger nanoscale swimmers lost apparent performance when privileged directional information was removed and receptor dynamics were represented. A micron-scale architecture achieved 63.6% success under its tested conditions, below the 70% robustness threshold. An abstract track-constrained Brownian ratchet achieved 100% success, declining to 12.1% when bias was mapped to explicit energetics and kinetics. Subsequent original-engine verification of a fixed active-curvature finalist across 320 matched seeds yielded 319/320 successes, versus 175/320 without gradient, 1/320 under gradient reversal, 172/320 with random control, 320/320 without temporal memory and 0/320 without propulsion. The memory-necessity gate therefore failed. These results identify limitations of the investigated computational architectures, rather than impossibility of DNA-based swimming or artificial chemotaxis. High numerical performance alone does not establish physical realizability or causal mechanism validity. No experimentally validated autonomous swimmer is claimed.

## 1. Introduction

DNA nanotechnology provides a route to programmable structures with nanoscale geometry, molecular recognition, and state-dependent behavior. DNA origami established that long scaffold strands can be folded into designed shapes with nanometer-scale spatial control [1], while later work demonstrated logic-gated DNA nanorobots capable of molecular sensing and conditional payload exposure [2]. These advances motivate a more ambitious question: can a DNA-based device not only sense molecular inputs, but also autonomously navigate a chemical gradient in a fluid environment?

Biological microorganisms solve related problems, but at very different scales and with highly evolved propulsion and signaling machinery. Escherichia coli chemotaxis is based on alternating runs and tumbles, with directional changes suppressed when temporal chemical conditions improve [3]. Adaptive signaling and memory are central to converting concentration history into a biased random walk rather than requiring direct knowledge of the gradient direction [4]. Sperm cells provide a complementary strategy: periodic sampling along circular or helical paths can be transformed into curvature and torsion changes that align trajectories with a chemoattractant gradient [5,6]. These mechanisms show that robust navigation need not rely on direct spatial comparison across the body; temporal sensing and structured trajectories can suffice.

However, transplanting these ideas to nanoscale devices creates a severe physical problem. Rotational diffusion increases rapidly as characteristic dimensions decrease. A structure that is tens of nanometers long can lose orientational memory on timescales far shorter than plausible receptor integration or mechanical actuation. In that regime, an algorithm that assumes persistent heading can appear successful numerically while being physically unrealizable. Conversely, constraining motion to a surface or track can convert Brownian fluctuations into potentially useful stochastic motion, but directional ratchets require genuine kinetic asymmetry and cannot extract work from equilibrium fluctuations without a nonequilibrium or chemically biased process [7].

The present work addresses these challenges through a staged computational falsification strategy. Rather than selecting one architecture and progressively tuning it toward a target metric, we repeatedly imposed stronger physical constraints and asked whether prior successes survived. The workflow began with a DNA-derived geometry, explored surface alignment and temporal steering, compared free-swimming and track-constrained alternatives, removed privileged controller information, introduced receptor adaptation, enlarged the swimmer toward bacterial scales, and finally mapped an abstract Brownian-ratchet winner onto explicit binding energetics and thermal transition rates. A fixed robustness gate and matched negative controls were used to prevent optimization from silently redefining success.

Our central finding is methodological as much as architectural: multiple apparently compelling solutions disappeared when hidden assumptions were removed. The resulting sequence exposes where autonomous gradient seeking is limited by Brownian physics, where scale helps, and where abstract control parameters fail to map onto plausible molecular mechanisms. This paper reports the computational design history through DSDS V136.3.13, including the completed bio-inspired tournament and its causal-ablation limitations.

### 1.1 Closest precedents and the novelty boundary

The proposed DSDS architecture sits at the intersection of several established research lines rather than duplicating a single prior system. DNA nanorobots already demonstrate programmable molecular recognition and triggered payload presentation in vivo [10]. DNA-origami motors demonstrate directed Brownian-ratchet motion [11], autonomous track-bound translation [12], and chemically fueled nanoscale actuation [13]. Separately, synthetic micro/nanomotors can exhibit fuel-dependent propulsion and, in some cases, directional responses to chemical gradients [8,9,17]. Biohybrid bacteriabots extend this concept by using living bacterial propulsion and native chemotaxis to steer synthetic cargo [15]. Finally, externally controlled magnetic microrobots have now demonstrated image-guided navigation under physiological flow and in large-animal vasculature [16].

These precedents are close in important but incomplete ways. DNA nanorobots provide structure, molecular logic, and actuation, but they do not autonomously swim through a vascular fluid by locally sensing and steering along a chemical gradient. Chemically powered microswimmers provide autonomous propulsion and gradient-responsive motion, but they generally lack DNA-programmable sensing and explicit internal temporal control. Biohybrid swimmers achieve genuine biological chemotaxis, but the sensing and motor apparatus is cellular rather than synthetic. Magnetic vascular microrobots demonstrate the strongest translational precedent for navigation in vessels, but their steering is imposed by external fields and imaging systems rather than by local autonomous chemical sensing.

Accordingly, the distinctive objective of DSDS is not any one component in isolation. It is the attempted integration of programmable DNA-derived structure, self-propulsion, physically local sensing, closed-loop gradient-seeking control, and operation under Brownian and vascular constraints, together with an adversarial simulation workflow that deliberately removes privileged information and progressively replaces abstract directional rules with explicit physical mechanisms. This distinction is important because recent reviews of artificial chemotaxis emphasize that apparent accumulation or speed modulation should not automatically be interpreted as true taxis; directional bias must be separated from passive phoretic drift, kinesis, and flow artifacts [17].

## 2. Computational Methods

### 2.1 Staged design and falsification workflow

The DNA Structural Device Studio (DSDS) workflow was used as an iterative computational design environment. Each major version represented a hypothesis test rather than a simple software release. Candidate mechanisms were first explored with reduced-order Brownian dynamics and adaptive parameter searches. Surviving candidates were then subjected to stronger physicalization, explicit ablations, and, where appropriate, a kill gate. This versioned progression preserved the provenance of both successes and failures and made it possible to distinguish algorithmic performance from physical plausibility.

| **Stage** | **Question** | **Key physicalization step** | **Outcome** |
|---|---|---|---|
| V136.3.2–3.3.1 | Can hybrid confinement + temporal sensing work? | Adaptive search and stochastic reorientation | Promising but fragile |
| V136.3.4 | Does it survive actual DNA geometry? | Hydrodynamics locked to 32.74 × 10.81 × 6.25 nm | Failed |
| V136.3.5–3.6 | Can Brownian motion be exploited on a track? | Alternative mechanisms; track constraint | Abstract ratchet passed |
| V136.3.7–3.9 | Can a 100–500 nm free swimmer navigate? | Scale-up; remove privileged direction; receptor adaptation | Apparent success then failure |
| V136.3.10–3.11 | Does a micron-scale vascular-compatible window exist? | Formal down-select and size/shape scan | Improved, but <70% robust |
| V136.3.12 | Is the track ratchet physically realizable? | Explicit binding ΔG, kon/koff, thermal transitions, shear detachment | Kill gate triggered |
| V136.3.13 | Can bio-inspired micron-scale mechanisms close the gap? | Run/tumble, helical, curvature, near-wall and hybrid mechanisms | Screening completed; causal qualification failed |

### 2.2 Geometry and Brownian dynamics

The recovered DNA-derived baseline geometry used in the decisive actual-geometry tests was approximately 32.74 nm long, 10.81 nm wide, and 6.25 nm high. Reduced-order translational and rotational diffusion coefficients were calculated from temperature, viscosity, and effective geometry. Slender-body approximations were used for elongated free swimmers, while near-wall corrections were introduced in surface-assisted models. The models were intentionally simplified and are not substitutes for boundary-element, Stokesian, or full geometry-resolved hydrodynamics.

**Rotational persistence. The orientational correlation time used here is τr ≈ 1/(2Dr), corresponding to the three-dimensional exponential orientation correlation convention. The historical simulator separately reports a length metric v/Dr, equal to 2vτr. We retain that archived metric when reporting historical results and distinguish it from the correlation-based length vτr. These conventions must not be interchanged; the historical candidate-selection calculations have not been fully audited for their sensitivity to the distinction.**

### 2.3 Chemical sensing and control

Early temporal-steering models used concentration history directly. Later versions explicitly removed access to the true gradient direction. V136.3.8 restricted the controller to receptor occupancy and history, adding receptor kinetics, memory, actuator delay, flow, shear, and wall effects. V136.3.9 introduced an adaptive bacterial-style signaling abstraction: receptor occupancy was high-pass filtered through an adaptation variable and short-term memory, and the resulting temporal signal modulated stochastic tumble frequency. Receptor dissociation constants were swept relative to background concentration to avoid the near-saturation regime observed in V136.3.8.

### 2.4 Candidate evaluation, robustness gates, and ablations

Searches used staged replication: broad low-replicate screens were pruned to smaller survivor sets, followed by deeper replication of finalists. A recurring robust-navigation gate required ≥70% success plus a mechanism-specific directional metric (for example active chemotactic index or transition bias). This threshold was deliberately held fixed across later studies rather than relaxed after near misses. Ablations included no gradient, reversed gradient, no self-propulsion, random steering/control, no memory, no adaptation, symmetric track geometry, no binding energy, and no multivalency. A mechanism was considered causally supported only when the full model materially outperformed appropriate negative controls.

### 2.5 Vascular compatibility screening

Vascular compatibility was treated conservatively but incompletely. Size/shape studies included a geometric penalty against small-vessel dimensions, with width penalized more heavily than length for elongated swimmers. This was explicitly not an in-vivo model: deformability, red-cell interactions, aggregation, margination, endothelial adhesion, thrombogenicity, immune clearance, biodistribution, and vessel heterogeneity were not simulated. Accordingly, a favorable geometric score was considered necessary but not sufficient for vascular suitability.

## 3. Results

Evidence scope. Sections 3.1–3.6 summarize historical screening results. Section 3.7 uses the recovered compact tournament review. Section 3.9 is supported by the archived original-engine source and individual matched-seed execution records. Historical numerical claims are not equivalent to independent reproduction of the earlier runs. The primary quantitative inference of this paper is restricted to the fixed-finalist causal verification in Section 3.9; earlier screening outcomes are contextual and remain unverified at the original-run level.

### 3.1 Early hybrid steering appeared robust until actual geometry was enforced

A hybrid confinement–temporal mechanism emerged as the leading reduced-order design in V136.3.2. Its best finalist achieved 85.6% success and mean active chemotactic index (CI) 0.563, with six robust finalists. A more physically constrained V136.3.3.1 retained three robust finalists; the best achieved 75.2% success and active CI 0.411 with a 5 nm wall gap, strong confinement (0.85), 4 Hz reorientation, and a large stochastic reorientation width (1.3 rad). The same candidate required rotational diffusion to be reduced to ∼17% of its free value.

The interpretation changed completely in V136.3.4, when hydrodynamic dimensions were locked to the recovered DNA structure rather than larger legacy effective radii. The best candidate then achieved 0% success across 220 replicates, active CI 0.00164, and mean heading error ∼1.568 rad. The free and confined rotational diffusion values were approximately 1.53×10^5 and 1.30×10^5 rad²/s, respectively. Thus, the previous apparent feasibility depended critically on an effective hydrodynamic scale that was inconsistent with the actual ∼33 nm device.

### 3.2 Brownian-compatible alternatives at the actual nanoscale remained weak

V136.3.5 deliberately abandoned persistent heading and compared six mechanisms at the actual nanoscale: surface-biased diffusion, gradient-dependent adhesion, a Brownian ratchet, a chemomechanical walker, a quasi-1D surface-track walker, and a collective/multivalent benchmark. None produced a robust finalist. The best Brownian-ratchet condition generated +35.7 µm mean displacement but traversed ∼1543 µm of microscopic path, yielding mean CI only 0.0231. The result suggested a measurable bias but not robust gradient navigation.

A track-constrained reformulation in V136.3.6 looked dramatically better. The binding-energy-ratchet abstraction produced 8/8 robust finalists, and the best condition achieved 100% success, ∼22.65 µm/s mean drift, 100% first-passage success, and an up/down transition ratio ∼1.98. This result was treated as provisional because the model still encoded the directional behavior in reduced-order transition rules rather than explicit molecular energetics.

### 3.3 Scaling the swimmer reduced Brownian disruption but exposed controller assumptions

The free-swimmer branch was then revisited over 100–500 nm lengths. In V136.3.7, persistent temporal steering appeared highly successful: all 10 finalists were robust, the mean success rate was 95.9%, and the best 500 × 100 nm design achieved 100% success with active CI 0.596. A minimum robust length of 200 nm was identified within that model. The rotational diffusion of the 500 nm best design (∼6.98 rad²/s) was roughly four orders of magnitude below the ∼6.8×10^4 rad²/s baseline reported for the original ∼33 nm geometry, demonstrating the expected scale advantage.

V136.3.8 then removed privileged directional information. The controller could see receptor occupancy and its history but not the gradient direction, and the simulation added receptor kinetics, memory, actuator delay, flow/shear, and wall effects. The best 400 × 100 nm candidate fell to 53.8% success and active CI 0.076; there were no robust finalists. Its mean receptor occupancy was ∼0.999, revealing a second problem: the sensor operated near saturation. Critically, random steering and no-gradient controls performed as well as or better than the full model in the independent ablations, invalidating the apparent chemotaxis.

### 3.4 Adaptive bacterial-style signaling produced a weak causal effect but not robust navigation

V136.3.9 addressed receptor saturation by sweeping Kd relative to background ligand and added adaptation/high-pass filtering before tumble-rate modulation. The best 500 × 100 nm design operated at mean final receptor occupancy 0.549, well inside the informative dynamic range. Nevertheless, it achieved only 38.1% success, active CI 0.0230, and mean excess drift 0.217 µm/s. No robust finalists were found and the formal causal-validation gate failed.

The ablations nevertheless contained a useful qualitative signal: reversed gradient produced negative mean drift, random steering degraded performance, and no self-propulsion eliminated success. Thus, the adaptive controller appeared to encode a weak causal chemotactic bias. However, adaptation and memory were not sufficiently important in the controls, and the effect size was far below the robustness target. The study therefore distinguished ’detectable bias’ from ’engineering-grade navigation.’

### 3.5 Micron scaling materially improved persistence but did not create a robust vascular-compatible window

A formal down-select (V136.3.10) compared a 500 nm free swimmer, the track binding-energy ratchet, and a 2 µm bacterial-scale swimmer under matched environmental conditions. None met the full gate. The micron-scale free swimmer ranked first with composite score 0.471, mean success 40.6%, worst-environment success 37.5%, and mean gradient drift +0.348 µm/s. The track ratchet ranked second (0.451), while the 500 nm free swimmer ranked third (0.333) and exhibited negative mean drift overall.

V136.3.11 then scanned lengths from 0.75 to 5 µm, aspect ratios 2–8, propulsion up to 40 µm/s, multiple viscosities, flows, shears, gradients, and signaling parameters. The best design was 3.0 × 1.0 µm (aspect ratio 3) at 40 µm/s. Across 280 replicates it achieved 63.6% success, active CI 0.195, mean excess gradient displacement 155.9 µm over 20 s, mean excess drift 7.79 µm/s, rotational persistence 5.52 s, and historical v/Dr length metric 441 µm (vτr ≈ 221 µm). Its geometric vascular score was 0.475. Despite this substantial improvement, there were zero robust finalists at the fixed 70% threshold, and no robust vascular-compatible overlap window was identified.

### 3.6 Physical mapping invalidated the abstract track-ratchet winner

V136.3.12 was designed as a commitment gate for the track architecture. It removed the arbitrary directional-bias parameter and required directional motion to emerge from DNA-scale track periodicity, geometric asymmetry, binding free energy, kon/koff kinetics, multivalency, local ligand concentration, thermal transitions, near-wall drag, and shear-induced detachment. The previously dominant track architecture did not survive this mapping.

The best physically mapped candidate used a 15 nm track period, asymmetry fraction 0.55, 8 kBT binding free energy, kon 5 Hz, koff 2 Hz, 20 nm wall gap, 50 s−1 shear, gradient strength 0.6, and monovalent binding. It achieved only 12.1% success, mean drift 0.141 µm/s, CI 0.00041, and an up/down transition ratio of 0.913—opposite the required directional bias. No robust finalists were found. The symmetric-track and no-binding-energy ablations did not produce the performance collapses expected from a functioning ratchet; in fact, removal of binding energy increased success in the follow-up control set. The pre-specified kill gate was therefore triggered, and the track ratchet was abandoned as the primary architecture.

### 3.7 Bio-inspired micron-swimmer mechanism tournament (V136.3.13)

The V136.3.13 gate was recorded as PASS_V136_3_13_MICRON_SWIMMER_FEASIBLE_BUT_CAUSAL_FRAGILE. We interpret this as passage of an internal computational screening gate with unresolved causal and implementation limitations, not proof of autonomous gradient seeking under complete vascular physics. The later original-engine matched-seed test in Section 3.9 addresses causal ablations; physical sensing and actuator/energy feasibility remain unresolved.

The review identifies a nominal minimum viable active-curvature configuration of 1.5 × 0.4 µm at 10 µm/s (100% success; active CI 0.979; geometric vascular score 0.775). This is a simulated finalist, not a fabrication-ready DNA design or a validated vascular-safety result. Run-and-tumble, helical klinotaxis, and hybrid temporal–helical steering produced no robust finalists in this tournament.

Active curvature steering had 96.4% mean finalist success and mean active CI 0.917; its best 3.0 × 1.0 µm finalist achieved 100% success across n = 260 trials, active CI 0.990, and 19.80 µm/s mean excess drift in its tested configuration. In independent n = 320 ablations, the full model achieved 100% success (active CI 0.989), versus 49.4% with no gradient, 0% with reversed gradient, 53.4% with random control, and 0% without propulsion. Nonetheless, removal of temporal memory retained 100% success and active CI approximately 0.990. Thus directional behavior depends on gradient and active steering in this abstraction, but temporal-memory necessity and a physically local, implementable controller remain unproven.

Near-wall alignment ranked first by mean finalist success (100%; mean active chemotactic index [CI] 0.960). However, its full-model ablation success was 100% and remained 100% with no gradient, reversed gradient, random control, or no temporal memory; corresponding active CIs remained approximately 0.98. The tournament therefore explicitly marked winner causal validation as false. Near-wall alignment must not be described as demonstrated autonomous chemotaxis.

V136.3.13 compared five bio-inspired mechanisms under the tournament’s reduced-order vascular/Brownian environment: near-wall hydrodynamic alignment, active curvature steering, bacterial run-and-tumble, helical klinotaxis, and hybrid temporal–helical steering. The compact review reports 50 finalists (10 per mechanism) and 20 robust finalists, split equally between near-wall alignment and active curvature steering. These are model-level robustness results, not experimentally or mechanically certified devices.

Completed analysis. The V136.3.13 compact review provides screening outcomes; the later original-engine matched-seed verification tests the fixed active-curvature finalist and fails the temporal-memory necessity gate. These are separate computational evaluations.

### 3.8 Summary of decisive gates

| **Version** | **Best apparent result** | **Physical challenge introduced** | **Final interpretation** |
|---|---|---|---|
| V136.3.4 | 0% success at actual ~33 nm geometry | True device scale | Nanoscale temporal steering not viable |
| V136.3.6 | 100% abstract track-ratchet success | 1D constraint but abstract transition bias | Promising hypothesis only |
| V136.3.7 | 100% best; 10/10 robust | 100–500 nm scale-up | Later invalidated by privileged control assumption |
| V136.3.8 | 53.8% best | Gradient direction hidden; receptor kinetics | No robust free swimmer |
| V136.3.9 | 38.1% best | Adaptive receptor signaling | Weak causal bias, not robust |
| V136.3.11 | 63.6% best at 3 × 1 µm | Micron scale + vascular geometry penalty | Near threshold but no robust overlap window |
| V136.3.12 | 12.1% best | Explicit physical track energetics/kinetics | Track-ratchet kill gate triggered |

### 3.9 Original-engine deterministic causal verification (320 paired seeds)

The original V136.3.13 simulate() function was preserved and evaluated on the frozen active-curvature finalist under six matched-seed conditions. Seeds were deterministically derived with SHA-256 to avoid Python session-dependent hash randomization. This is a new paired evaluation of the frozen finalist, not a byte-identical replay of the historical candidate search.

Full-model success was 319/320 (99.69%); no-gradient 175/320 (54.69%); reversed-gradient 1/320 (0.31%); randomized control 172/320 (53.75%); no-temporal-memory 320/320 (100%); and no-self-propulsion 0/320 (0%). Mean excess displacement was 393.34 µm for the full model, 37.42 µm without gradient, and −393.21 µm under gradient reversal.

The paired success advantage over the no-gradient condition was 45.0 percentage points (bootstrap 95% CI 39.69–50.63 points), and over random control 45.94 points (95% CI 40.31–51.56 points). Reversed-gradient success was 99.38 points below the full model. The full model minus the no-memory condition differed by −0.31 points (95% CI −0.94 to 0), with no evidence that the hypothesized temporal-memory component was necessary. Thus the overall decision was FAIL_CAUSAL_GATES despite strong gradient-dependent performance in this reduced-order implementation.

An independently implemented reduced-order stress test (V136.3.14) had previously failed its own causal-performance gate. Because it was not the original simulator, the disagreement does not establish that the V136.3.13 model is irreproducible; it instead underscores sensitivity to implementation and the need for mechanistic and physical validation. Neither experiment demonstrates native oxDNA function, DNA fabrication, or vascular safety. Figures 5 and 6 show the archived trial-level reanalysis.

## 4. Discussion

### 4.1 The dominant constraint shifted from Brownian physics to information and actuation

At the original DNA-device scale, the central limitation was straightforward: orientational information disappeared far faster than the assumed sensing and actuation loops could exploit it. Enlarging the swimmer reduced rotational diffusion by orders of magnitude, eventually producing persistence on second timescales in the micron regime. Yet this did not automatically create chemotaxis. Once controller access was restricted to physically measurable signals, the problem shifted from ’can the swimmer keep a heading?’ to ’can receptor history be converted into a sufficiently strong, causal bias in motion?’ V136.3.8 and V136.3.9 show that these are distinct requirements.

### 4.2 Apparent optimization success can be a symptom of hidden nonphysical assumptions

A recurring pattern was that broad searches produced highly attractive winners under one abstraction level, but those winners disappeared when the abstraction was tightened. The hybrid temporal mechanism fell from 85.6% to 0% when actual geometry was enforced. The 100–500 nm free swimmer fell from a nominal 100% best result to 53.8% when privileged directional information was removed. The binding-energy track ratchet fell from 100% abstract success to 12.1% after its bias was mapped onto explicit track energetics and thermal rates. This sequence argues strongly for adversarial model refinement: a simulation campaign should be designed not only to optimize a candidate, but also to discover what assumptions are carrying the result.

### 4.3 The micron regime remains scientifically interesting

The free-swimmer branch should not be interpreted as disproven in general. The 3 × 1 µm result in V136.3.11 achieved substantial directed displacement and a 63.6% success rate under the current reduced-order controller. Rotational persistence increased to ∼5.5 s, showing that the system had entered a qualitatively different dynamical regime from the nanoscale device. The remaining gap to the 70% gate may or may not be closable by more faithful biological locomotion mechanisms. V136.3.13 subsequently tested structured helical trajectories, curvature steering, near-wall alignment and hybrid schemes. The original-engine causal test did not establish temporal-memory necessity.

### 4.4 Why the track-ratchet result is a useful negative result

The failure of V136.3.12 is informative because it demonstrates the difference between a biased random-walk rule and a physically realizable molecular ratchet. At equilibrium, spatial asymmetry alone does not guarantee useful directional work; kinetic asymmetry and nonequilibrium driving must be represented consistently [7]. The abstract V136.3.6 formulation effectively encoded favorable transitions, whereas V136.3.12 required those transitions to emerge from geometry and energetics. The resulting collapse, together with weak ablation specificity, suggests that the prior ’winner’ was an artifact of the reduced-order transition model rather than a credible molecular machine.

### 4.5 Implications for DNA-based autonomous devices

Several design principles emerge. First, sub-100-nm free-swimming chemotaxis is extraordinarily challenging when the controller relies on orientational persistence. Second, increasing size can fundamentally change the Brownian regime, but the sensing and actuation mechanism must still be causal and physically local. Third, a surface or track can reduce the dimensionality of the problem, but it introduces new requirements: attachment, kinetic asymmetry, nonequilibrium driving, and resistance to shear. Fourth, vascular compatibility cannot be inferred from geometric fit alone. Finally, design-search algorithms should preserve negative controls and immutable acceptance criteria; otherwise, a sufficiently large parameter search can optimize simulation artifacts rather than devices.

### 4.6 Position relative to prior nanorobotic and microswimmer systems

The literature comparison clarifies why the present work should be interpreted as an integration and falsification study rather than a claim of an experimentally realized autonomous vascular nanorobot. DNA origami provides unusually precise structure and molecular programmability, while recent DNA motors show that directional, autonomous, and chemically fueled motions can be engineered at the nanoscale [11–13]. Artificial and biohybrid microswimmers provide precedents for self-propulsion and tactic behavior [8,9,14,15], and magnetic microrobots provide a compelling precedent for controlled motion in vascular settings [16]. DSDS combines design questions drawn from all of these areas but imposes a different requirement: navigation must arise from local information and physically realizable bias rather than an external operator, privileged gradient vector, or abstract transition rule.

This positioning also sharpens the interpretation of the negative results. The collapse of the abstract track ratchet after explicit energetic mapping mirrors the broader requirement that a Brownian machine must be driven out of equilibrium to sustain directionality [7,11]. Likewise, the failure of nanoscale temporal steering after restoration of the true ∼33 nm geometry is consistent with the severe scaling of rotational diffusion, whereas the stronger performance of the micron-scale branch brings DSDS into the same dynamical regime occupied by many biological and engineered microswimmers. The remaining scientific question is therefore not whether chemotaxis, DNA actuation, or vascular microrobotics exists separately, but whether these capabilities can be combined into a synthetic, locally autonomous architecture without reintroducing hidden nonphysical assumptions.

Experimentally characterized DNA-based swimmers further define the novelty boundary. Patiño Padial et al. demonstrated fuel-dependent motion of enzyme-functionalized DNA tubes and externally triggered propulsion inhibition using strand displacement [18]. Paffen et al. showed that spatial enzyme loading on DNA origami nanorods affects fitted propulsion, with maximum motility at intermediate coverage [19]. Their measurements in a glycerol-containing medium indicate enhanced diffusion rather than established persistent autonomous steering. Song et al. reported gradient-responsive nanomotors on a non-DNA structural chassis [20]. These precedents motivate experimentally grounded propulsion models but do not validate the specific temporal-memory controller examined here. The present study tests an integration hypothesis, not the existence of synthetic propulsion or chemotaxis.

## 5. Limitations

**Reduced-order hydrodynamics:** The models use approximate drag and rotational-diffusion expressions rather than geometry-resolved Stokes/BEM calculations.

**Simplified chemistry:** Ligand fields, receptor kinetics, adaptation, binding energetics, and actuation are abstracted and are not tied to a specific experimentally validated molecular implementation.

**Propulsion:** Self-propulsion speeds are prescribed rather than derived from a chemically explicit motor or catalytic mechanism and its fuel/energy budget.

**Blood model:** Flow and shear are parameterized; red blood cells, plasma rheology, pulsatility, branching vessels, endothelial glycocalyx, margination, adhesion, and immune clearance are not modeled.

**Structural mechanics:** The study uses recovered geometry from prior DSDS/oxDNA-related work, but the later swimmer bodies are not yet represented as fully designed, mechanically validated DNA origami structures at micron scale.

**Success definitions:** The 70% robustness gate is an engineering choice, not a biological theorem. It is intentionally conservative but should be complemented by task-specific endpoints in future work.

**No experimental validation:** All findings are computational. No claim is made that any architecture can presently be fabricated, powered, controlled, or safely deployed in vivo.

## 6. Conclusions

This staged simulation study did not identify a validated autonomous vascular DNA micro/nanoswimmer. Historical results indicate that Brownian rotation, privileged directional information and abstract transition bias can materially change apparent performance. The original-engine matched-seed verification provides the strongest recoverable quantitative evidence: high full-model success and gradient-dependent displacement did not establish the proposed temporal-memory mechanism, because eliminating memory preserved success. The recorded decision was FAIL_CAUSAL_GATES. The findings falsify specific modeling and mechanism claims under the investigated conditions, not DNA-based swimming in general.

Future research should use experimentally characterized propulsion, physically local sensing and independent mechanistic controls before extrapolation to biological environments.

## 7. Data and Code Availability

The swimmer-specific reproducibility evidence [22] is publicly deposited at https://doi.org/10.5281/zenodo.25021872. It contains the V136.3.13 compact review, original-engine source and paired records, V136.3.14 stress test and V136.3.15 statistical closure. The five original archive hashes and 1,920 trial records were checked; paired statistics were recalculated. Public copies omit private storage configuration and cache files; curation and checksums are documented. No simulator was rerun.

Earlier screening results remain historical; Figures 1-4 and conceptual illustrations have not been independently regenerated. The separate DSDS FRET Design Core [21] (https://doi.org/10.5281/zenodo.25020452) addresses FRET reporter design and does not contain or reproduce the swimmer simulations.

**Table 1.** Closest precedent families and the specific capability gap addressed by the DSDS design objective. The comparison is functional rather than a claim that any one precedent implements the complete DSDS architecture.

| **Precedent family** | **Demonstrated capability** | **Relationship to DSDS** |
|---|---|---|
| DNA origami nanorobots | Molecular recognition, logic-gated response, targeted payload exposure in vivo. | Strong precedent for programmable DNA structure and sensing; lacks free-swimming autonomous gradient navigation. |
| DNA-origami motors / ratchets | Directed rotary Brownian-ratchet motion, autonomous movement on origami tracks, chemically fueled actuation. | Strong precedent for DNA-based motion and energy transduction; motion is local/track-bound rather than vascular chemotaxis. |
| Chemically powered micro/nanomotors | Self-propulsion; fuel-dependent motility; some directional responses in chemical gradients. | Closest nonliving precedent for autonomous chemotaxis; generally lacks DNA-programmable temporal sensing/control. |
| Run-and-tumble nonliving swimmers | Chemically coupled stochastic switching can create bacteria-like tactic behavior. | Mechanistically close to DSDS temporal steering, but not integrated with DNA structure or vascular design. |
| Bacteria-driven biohybrid swimmers | Living bacteria propel synthetic cargo and retain native chemotactic sensing. | Closest functional precedent for cargo-bearing chemotaxis; autonomy comes from a living cell, not a synthetic controller. |
| Magnetic vascular microrobots | Controlled navigation under physiological flow, imaging guidance, targeted delivery in vascular models and large animals. | Closest vascular-navigation precedent; guidance is externally imposed rather than locally autonomous. |
| Sperm / helical klinotaxis | Periodic 3D sampling along helical paths converts temporal chemical signals into steering. | Biological precedent for the helical/temporal strategy selected for the micron-scale DSDS branch. |
| DSDS objective | Programmable structure + propulsion + local sensing + closed-loop gradient seeking + vascular/Brownian physicalization. | Integration target; computational only and not yet experimentally validated. |

**Figure 1.**
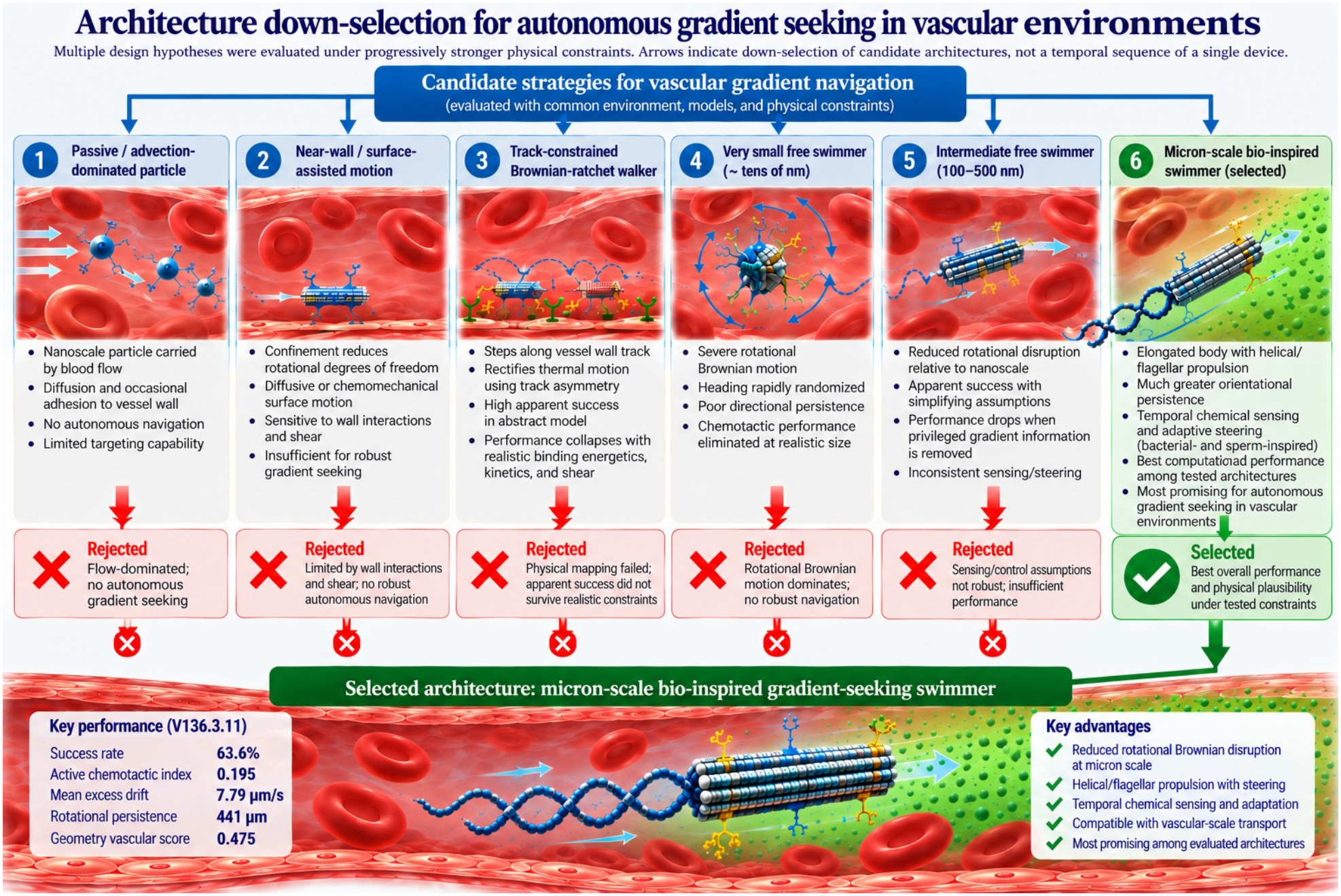
Architecture down-selection for autonomous gradient seeking in vascular environments. Six candidate strategies were evaluated under progressively stronger physical constraints; arrows represent comparative selection, not sequential transformations of one device. The micron-scale bio-inspired swimmer is the leading computational research direction, not a physically validated device. Its reported V136.3.11 success rate (63.6%) remained below the predefined 70% robustness gate. Historical illustration; original figure-generation data have not been independently recovered.

**Figure 2.**
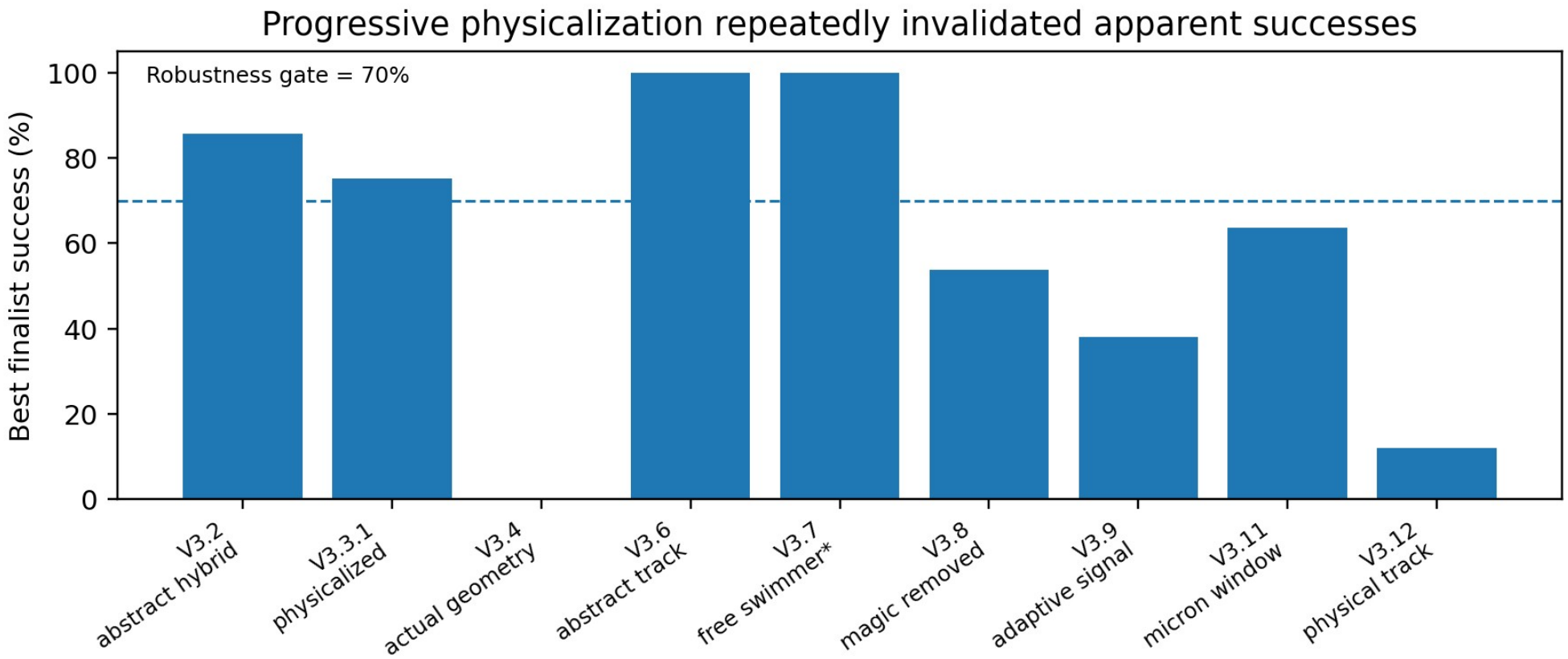
Best finalist success across the progressive DSDS validation sequence. The dashed line marks the fixed 70% robustness gate. Asterisks denote stages later shown to contain nonphysical or privileged assumptions. Historical illustration; original figure-generation data have not been independently recovered.

**Figure 3.**
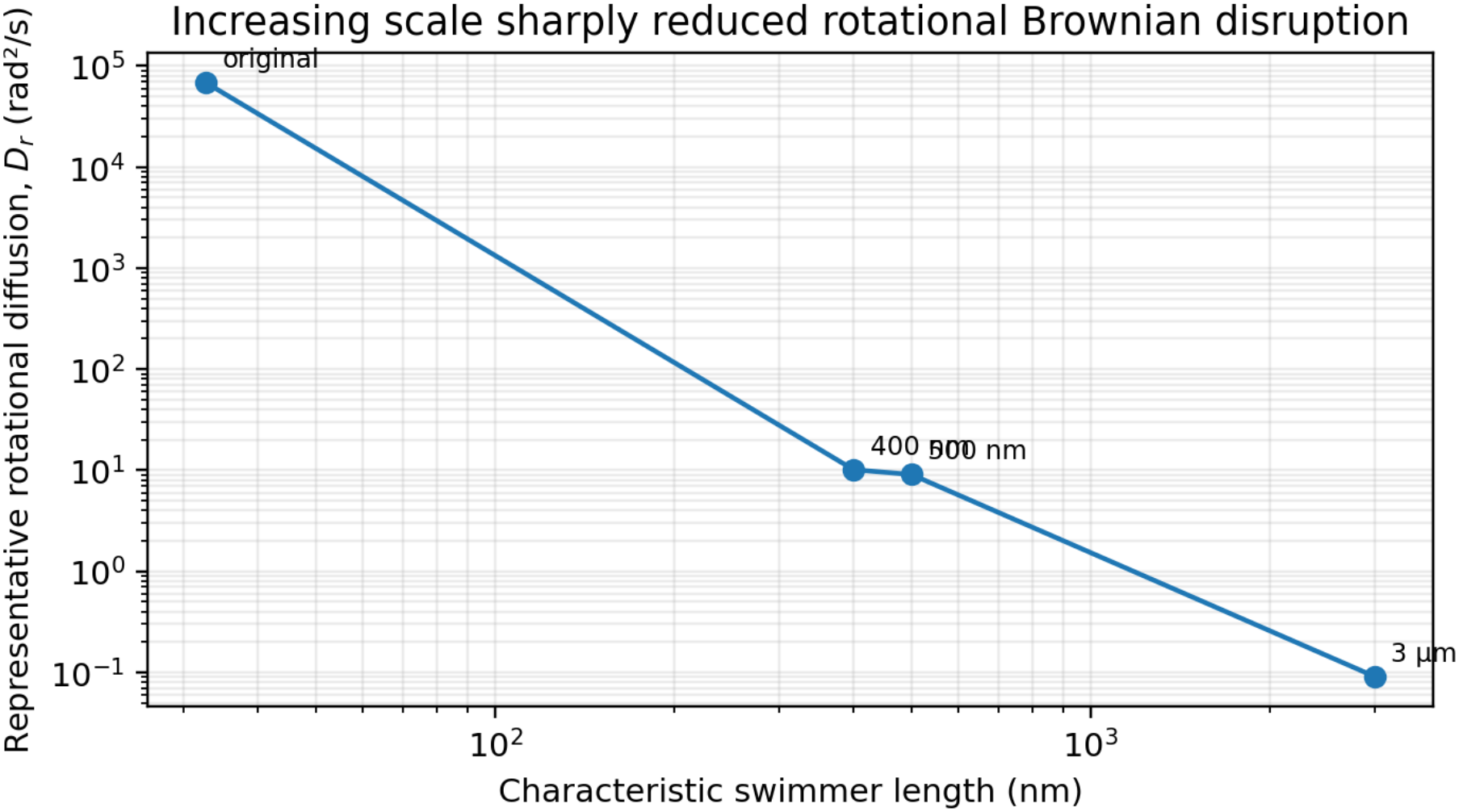
Representative rotational diffusion values from successive swimmer scales. Values come from the corresponding DSDS reduced-order models and are shown to illustrate the strong scale dependence, not as a universal geometry-independent law. Historical illustration; original figure-generation data have not been independently recovered.

**Figure 4.**
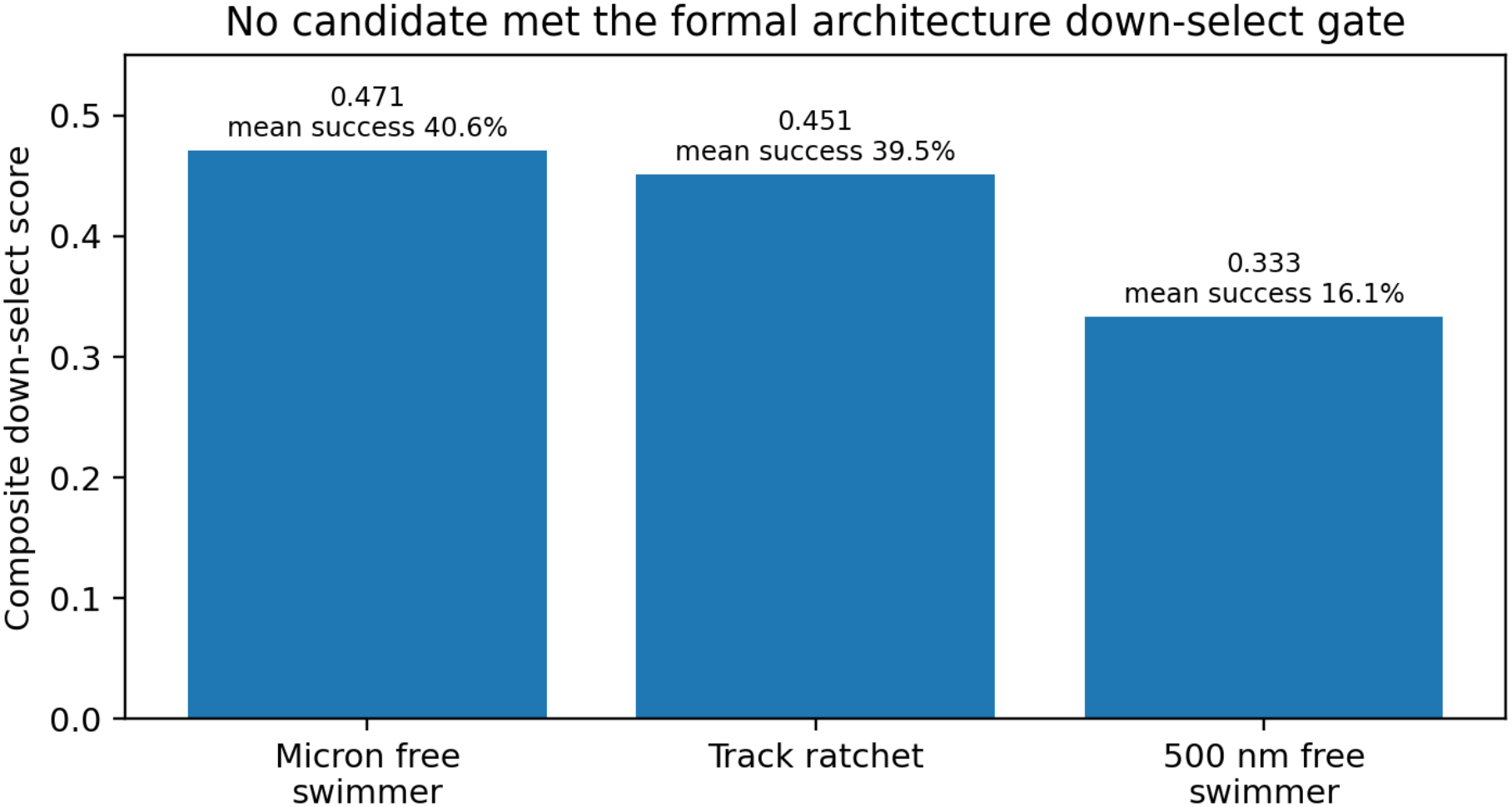
Composite architecture down-select in V136.3.10. No architecture met the full gate, but the micron-scale free swimmer ranked highest. Historical illustration; original figure-generation data have not been independently recovered.

**Figure 5.**
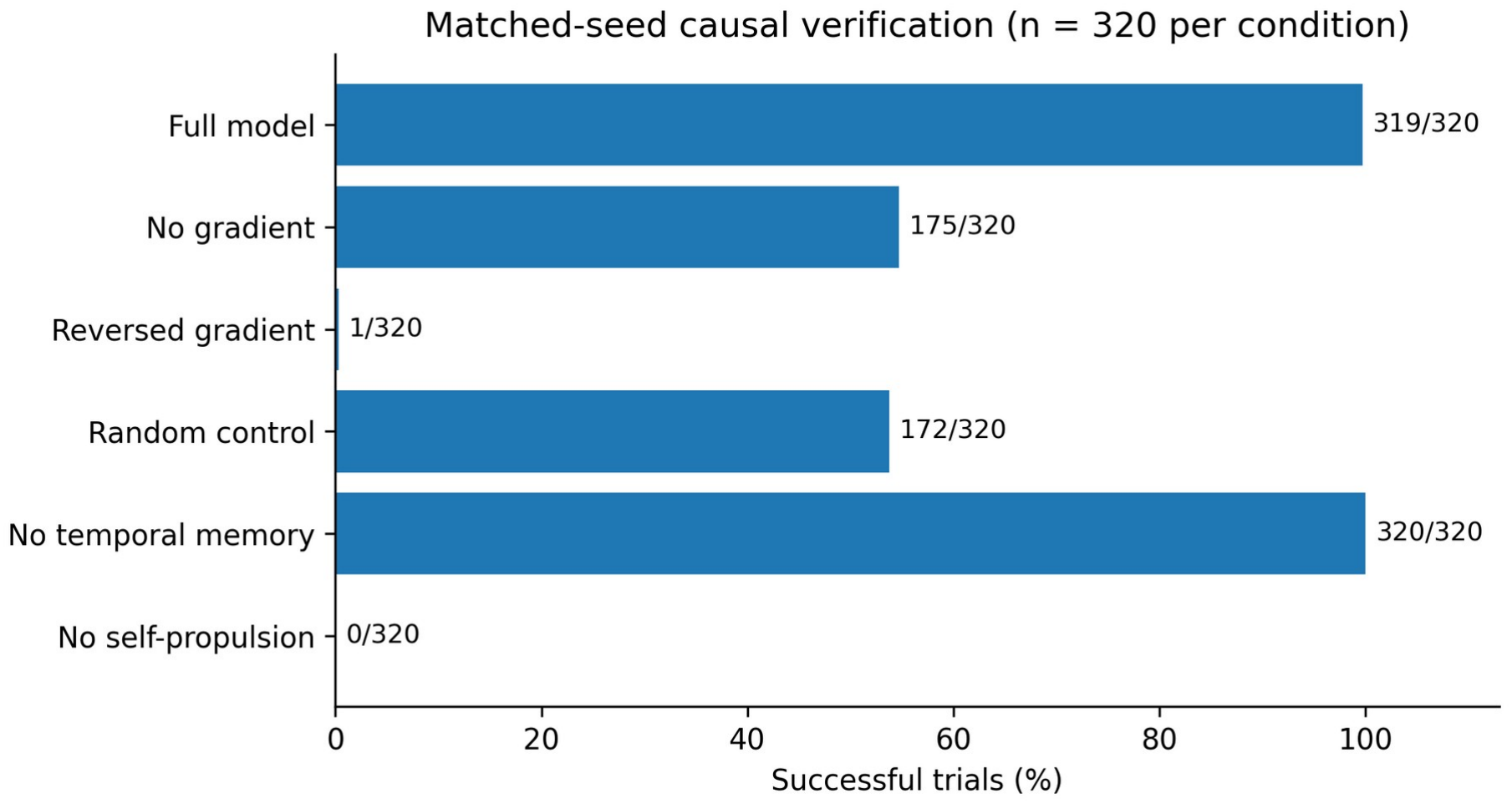
Matched-seed success counts for the fixed active-curvature finalist. The no-memory condition retained full success; the causal gate failed.

**Figure 6.**
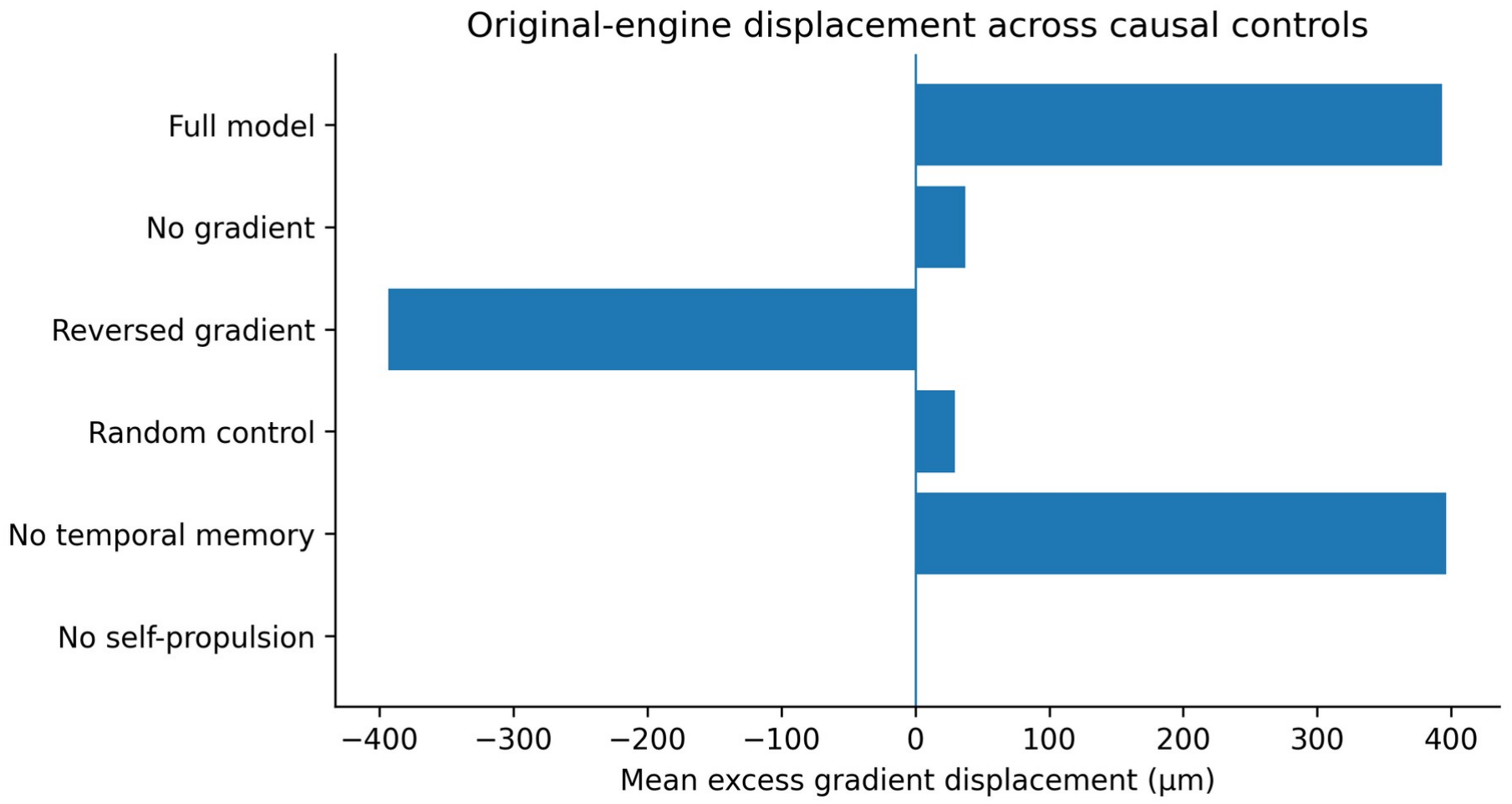
Mean excess gradient displacement across the same six conditions. Both figures were generated from the archived 1,920 trial records; no new simulation was performed.

## License

The author licenses the manuscript under Creative Commons Attribution 4.0 International (https://creativecommons.org/licenses/by/4.0/). Software and third-party materials retain their applicable licenses.

## Appendix A. Supplementary conceptual illustrations

**Supplementary Figure S1.**
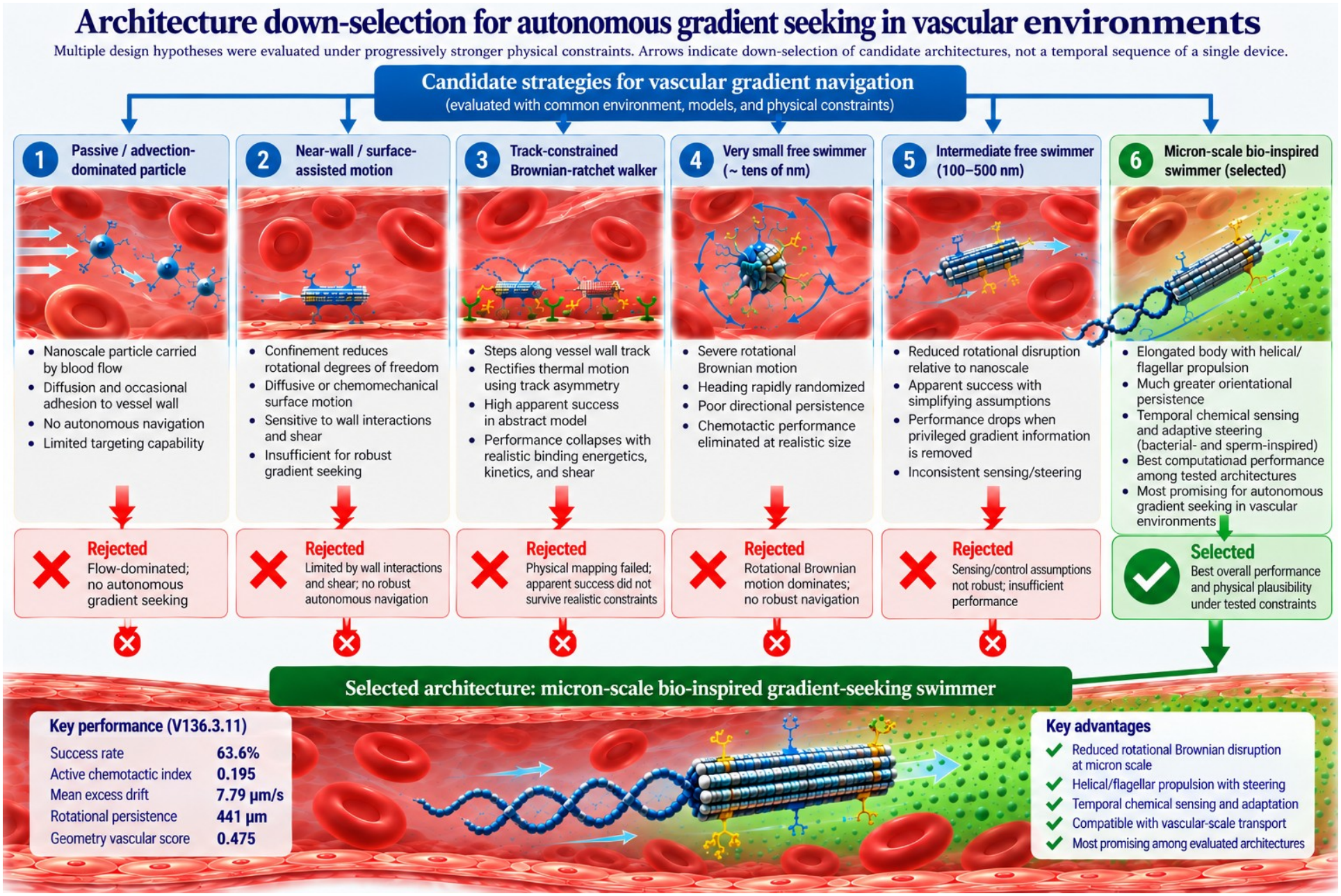
Alternate architecture down-selection illustration (conceptual; not independent simulation evidence). Illustrative architecture down-selection. This visualization summarizes hypotheses and model-dependent decisions; it does not establish a fabricated or experimentally validated vascular swimmer. Numerical annotations derive from the computational manuscript and require verification against archived run outputs before submission.

**Supplementary Figure S2.**
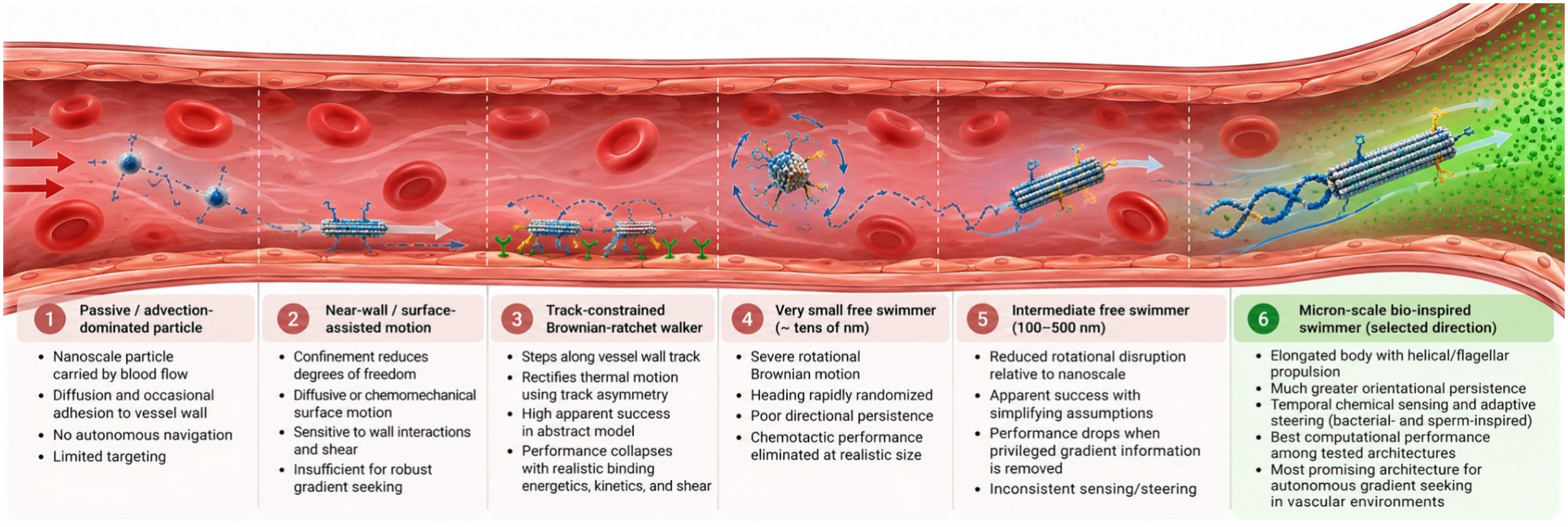
Conceptual vascular navigation scene Conceptual rendering, not a simulation snapshot or evidence of in-vivo navigation. The adjacent designs represent alternative hypotheses, not successive states of a single device.

## Appendix B. Structural provenance and native-simulation acceptance

The architecture tournament reported in this manuscript uses reduced-order models. It must be distinguished from subsequent efforts to recover source CAD and initialize a specific frozen DNA origami model in native oxDNA. These are different validation layers and neither substitutes for the other.

The frozen structural control and edited models each contain 14,364 nucleotides. The control contains 175 strands and the edited topology 174 strands. Both reference the same initial configuration hash (SHA-256 3866ded6426a52e7c0a0ff4340970fd7078f1f5df9b7dc64a14007c485a5ed67). The recovered historical caDNAno full_origami.json contains 29 virtual helices and 15,620 occupied scaffold/staple positions (8,094 scaffold; 7,526 staple). No documented CAD-to-frozen topology transformation has yet been established.

In the historical native oxDNA recovery run associated with this swimmer study, the control and edited models both failed their 20-step preflight with a bonded-neighbor distance error at indices 4567–4568 (d = 0.475906 in the engine diagnostic). This is a simulation initialization failure, not evidence of successful native dynamics, and it does not prove the physical impossibility of the proposed design.

A structural validation pass requires a traceable source design, a documented conversion and assembly chain, native simulator initialization, a completed smoke simulation, and interpretable observables. None of the micron-scale performance statistics should be described as native oxDNA validation or experimental demonstration.

## Appendix C. Reproducibility and release requirements

The accompanying evidence package supports the principal fixed-finalist causal test and regenerated figures. Complete source, inputs, seeds and raw results for the earlier historical screening stages remain unavailable in this package; those stages are contextual rather than independently reproduced evidence.

Release DSDS software only after installation, smoke tests, example execution, license/dependency audit, and evidence provenance gates pass. A working architecture outline is not itself a validated DSDS 1.0 software release.

## Appendix D. V136.3.13 evidence and interpretation

Source: DSDS_PLATFORM_V136_3_13_BIO_INSPIRED_MICRON_SWIMMER_MECHANISM_TOURNAMENT_COMPACT_REVIEW_OUTPUTS (1).zip, containing STATE.json, DECISION.json, FINALISTS.csv and ABLATIONS.csv. SHA256: e9b46d9bc047ccbc80eb77bac26eaf42e347765b1c7dd617be7c5daf8c105dc3.

Internal gate: PASS_V136_3_13_MICRON_SWIMMER_FEASIBLE_BUT_CAUSAL_FRAGILE. Winner causal validation: false.

The compact review supplies the tournament summary; the subsequently recovered original V136.3.13 runner and the deterministic 320-seed verification are documented in Appendix E. These results remain reduced-order computational evidence, not experimental or native-oxDNA device validation.

Figure 1 remains the architecture down-selection diagram. Its “selected” label refers to a direction for continued computational investigation, not a verified physical device. The conceptual panoramic vascular image should not be treated as an observed experiment.

**Evidence status: original-engine paired verification completed; temporal-memory necessity not established.**

## Appendix E. Original-engine paired-verification provenance

Source: DSDS_V136_3_13_ORIGINAL_ENGINE_ALL_OUTPUTS.zip, results/decision.json, results/paired_trials.csv and results/SCIENTIFIC_REPORT.md. Reported decision: FAIL_CAUSAL_GATES. The original simulation function was unchanged; the finalist was fixed; seeds were deterministic and matched across ablations. The test does not establish a functioning physical swimmer.

**Software and device-design scope. The present manuscript does not validate a natural-language-to-device design interface or a physical DNA swimmer. Subsequent DSDS platform development and native assembly qualification are separate investigations and do not substitute for swimmer-specific functional validation.**

